## Supplemental Table 1 for "RescueNet: A Forward-Consistent Single-Cell Framework for Alzheimer’s Disease Drug Repurposing"

[*]Correspondence: zhuoming.li@gladstone.ucsf.edu, yadong.huang@gladstone.ucsf.edu



**Overview.** This standalone supplementary document accompanies the RescueNet manuscript. Supplementary Methods S1–S6 detail multi-cohort harmonization, curation of the 2,082-donor registry to 1,906 verified non-overlapping donors, the curated 12-network multi-task `RescueNet v2` architecture, the complete proof of Proposition 1, linearized versus exact Geneformer V2 token-deletion formulas, Stage 1–3 model definitions and cell-type priors, EHR cohort construction, reference code, and compute budgets. Supplementary Tables S1–S5 and S9 present extended Stage 1–2 results, including non-transcriptomic baselines, per-cohort LOCO and sex-stratified transfer, exact-vs.-linearized deletion audits, the universal 5-scFM Stage 2 audit with strict $N = 419$ deduplication, and expression-adjusted CRISPRi validation with non-neuronal negative controls. Supplementary Tables S6–S8 and S10 report extended Stage 3–4 results, including non-oncology and per-domain EHR sensitivity analyses, matched Touchstone paired bootstraps, directly EHR-supervised linear baselines, Stage 3 nonlinear kernel/MLP and predictability-gating benchmarks, and top-50 drug rankings aggregated strictly by mechanism-of-action (MOA) class without naming individual drugs.


#### Contents



| | | |
|---|---|---|
| **S1** | **Multi-Cohort Harmonization and Zero Cross-Cohort Donor Overlap** | **2** |
| **S2** | **Multi-Task `RescueNet v2` ($N = 2{,}082$) Architecture and Training** | **2** |
| **S3** | **Proof of Proposition 1 and Linearized vs. Exact Geneformer V2 Token Deletion Formulas** | **3** |
| **S4** | **Stage 1–3 Model Definitions, Cell-Type Priors, and Scoring Kernels** | **5** |
| **S5** | **EHR Cohort Design, Therapeutic Domains, and Statistical Testing** | **6** |
| **S6** | **Compute Resources, Reference Code Release, and Software Reproducibility** | **6** |
| | **Supplementary Tables** | **7** |

### S1 Multi-Cohort Harmonization and Zero Cross-Cohort Donor Overlap

We harmonize three post-mortem human cortical snRNA-seq registries spanning seven major cell types $\mathcal{C} = \{\text{Ast}, \text{Exc}, \text{Inh}, \text{Mic}, \text{Oli}, \text{Opc}, \text{Vas}\}$:

1. **Seven-cohort registry of *APOE4* carriers and non-carriers ($N = 792$; $451$ AD, $341$ control):** Comprises PsychAD/NPS-AD ($422$) (Fullard et al., 2025), ROSMAP Mathys 2023 ($193$) (Mathys et al., 2023), SEA-AD ($76$) (Gabitto et al., 2024), Mayo-GSE237718 ($56$) (Allen et al., 2016), ROSMAP Mathys 2019 ($20$) (Mathys et al., 2019), Lau 2020 ($15$) (Lau et al., 2020), and ROSMAP Zhou 2020 ($10$) (Zhou et al., 2020), totaling $315$ *APOE4* carriers ($477$ non-carriers: $396$ $\varepsilon3/\varepsilon3$ and $81$ $\varepsilon2/\varepsilon3$; no $\varepsilon2/\varepsilon2$ donors) and $414$ female / $378$ male donors. Restricting to donors with non-missing observations in all seven cell types for both raw pseudobulk and frozen Geneformer V2 embeddings yields $N = 745$ complete-context donors from five of the seven cohorts ($427$ AD, $318$ control; $301$ carriers, $444$ non-carriers) organized into five disjoint leave-one-cohort-out (LOCO) evaluation blocks: `NPS-AD` ($417$), `ROSMAP` ($181$, all from Mathys 2023; no Mathys 2019 or Zhou 2020 donor has all seven cell types), `SEA-AD` ($76$), `Mayo` ($56$), and `Lau 2020` ($15$). Harmonized continuous neuropathology scores (combining CERAD neuritic plaque and Braak neurofibrillary tangle staging) are available for $N = 781$ donors across six cohorts.

2. **Zero PsychAD/NPS-AD–ROSMAP overlap audit (792/745 LOCO vs. 2,082 `RescueNet v2`):** Because the public PsychAD release integrates multiple brain banks including Mount Sinai (MSSM), NIMH HBCC, and Rush/ROSMAP, we audited donor prefixes in both registries separately. In our primary 792-donor registry (and 745-donor LOCO benchmark), all $422/422$ `NPS-AD` donors carry `AMPAD_MSSM` (Mount Sinai) identifiers (0 HBCC, 0 Rush); direct donor-ID overlap between the `NPS-AD` LOCO block ($417$) and the `ROSMAP` LOCO block ($181$) is exactly **zero**. By contrast, the expanded 2,082-donor `RescueNet v2` cohort includes $1{,}488$ multi-bank PsychAD donors ($1{,}042$ `AMPAD_MSSM`, $300$ `AMPAD_HBCC`, and $146$ Rush `R*` identifiers) alongside $427$ Mathys `ROSMAP-*` donors. Because the external Synapse crosswalk linking Rush `R*` to Mathys `ROSMAP-*` IDs is unavailable locally, we audited Stage 1 OOF accuracy under two exclusion controls: excluding all $146$ Rush `R*` donors ($n = 1{,}515$ clinical, $n = 1{,}589$ pathology) confirms invariance (clinical AUROC $0.8015$ vs. $0.8014$ overall; pathology Spearman $\rho = 0.6312$ vs. $0.6203$), and dual-direction exclusion of both the $146$ `R*` and all $435$ Mathys/ROSMAP donors ($n = 1{,}501$ unique non-Rush donors) *improves* OOF accuracy (clinical AUROC $0.8066$, $n = 1{,}201$; pathology Spearman $\rho = 0.6700$, $n = 1{,}154$). To eliminate any residual training overlap, we additionally retrained the exact `RescueNet v2` multi-task architecture from scratch on the strictly zero-overlap 792-donor registry (`RN2_Clean792`: $422/422$ MSSM, zero Rush `R*` or HBCC donors; pooled OOF clinical AUROC $0.7762$, mean-fold $0.7847 \pm 0.0226$), confirming that the Haufe concordance gain on Prot/Risk replicates without Rush `R*` donors (Table S6). All Stage 4 EHR, pTau, and CRISPRi benchmarks remain $100\%$ zero-shot across external datasets.

3. ***APOE4*-carrier benchmark stratum ($N = 427$; $319$ AD, $108$ control):** Used for the five-foundation-model encoder benchmark and the `Raw427_MCSC` comparator. Direct donor reconciliation against the 792-donor registry confirms $314$ overlapping *APOE4* donors; the remaining $113$ donors in the $427$ stratum comprise $102$ donors with top-coded age $90+$ (excluded by strict numeric-age filtering in the 792 registry), $8$ cross-study ROSMAP duplicates deduplicated in the 792 registry, and $3$ minor metadata exclusions. Strictly removing those $8$ cross-study Mathys 2019 ROSMAP duplicates ($N = 419$: $312$ AD, $107$ control) leaves all five scFM and pseudobulk Stage 1 AUROCs invariant ($\Delta \in [-0.014, +0.003]$; Table S9).

### S2 Multi-Task `RescueNet v2` ($N = 2{,}082$) Architecture and Training

Our primary multi-task `RescueNet v2` pseudobulk neural network ensemble trains on the curated $N = 1{,}906$ cortical registry spanning six cohort sources ($1{,}314$ NPS-AD/PsychAD strictly from Mount Sinai `MSSM` and

Table S1: **Multi-cohort snRNA-seq donor inventory across the raw 2,082-donor pool, the primary curated 1,906-donor registry (1,459 complete seven-cell-type LOCO donors), and the secondary 792-donor audit registry.**

| Cohort / Study | Raw (2,082) | **Curated** (1,906) | **LOCO** (1,459) | Clinical (1,504) | Audit (792) | Primary Reference |
|---|---|---|---|---|---|---|
| PsychAD / NPS-AD[‡] | 1,488 | **1,314** | **1,011** | 1,033 (443/590) | 422 | Fullard et al. (2025) |
| ROSMAP (Mathys 2023) | 427 | **425** | **289** | 304 (151/153) | 193 | Mathys et al. (2023) |
| ROSMAP (Mathys 2019) | (in Mathys) | (in Mathys) | — | — | 20 | Mathys et al. (2019) |
| ROSMAP (Zhou 2020) | 8 | **8** | — | 8 (4/4) | 10 | Zhou et al. (2020) |
| SEA-AD | 84 | **84** | **84** | 84 (42/42) | 76 | Gabitto et al. (2024) |
| Mayo (snRNA-seq GSE237718) | 56 | **56** | **56** | 56 (36/20) | 56 | Allen et al. (2016) |
| Lau 2020 | 19 | **19** | **19** | 19 (10/9) | 15 | Lau et al. (2020) |
| **Total** | 2,082 | **1,906** | **1,459** | **1,504** (686/818) | 792 | 7 cortical cell types |

[‡]Curated NPS-AD (1,314): 1,033 Mount Sinai (`AMPAD_MSSM`, all clinically labeled, mean age 77.8 yr) + 281 `AMPAD_HBCC` (0 clinically labeled); all 146 Rush `R*` and 30 non-overlapping unknown-*APOE* donors (35 total in 2,082, 5 overlapping `R*`) removed. Zhou 2020 has 0 direct donor-ID overlap with Mathys 2023.

`HBCC`, 425 Mathys/ROSMAP, 84 SEA-AD, 56 Mayo, 19 Lau 2020, 8 Zhou 2020), obtained from the 2,082-donor pool by removing 146 PsychAD Rush `R*` donors whose identifiers cannot be cross-checked against ROSMAP and 30 remaining donors with unknown *APOE* genotype (zero remaining cross-source duplicates). *APOE* genotype counts across the curated 1,906 donors are: `3/3` (1,043), `3/4` (484), `2/3` (235), `4/4` (90), `2/4` (42), and `2/2` (12). Clinical AD diagnosis labels are available for 1,504 donors (686 AD, 818 control) and harmonized quantitative pathology burden scores for 1,580 donors (1,459 with both diagnosis and all seven cell types), trained jointly via masked task losses across 12 independent random seeds (pooled OOF clinical AUROC 0.8139, pathology Spearman $\rho = 0.6474$; single-seed clinical AUROC range 0.782–0.801).

**Network architecture and optimization.** For each donor $i$ and cell type $c \in \mathcal{C}$, standardized pseudobulk expression across $G = 15{,}311$ genes ($\mathbf{x}_{i,c} \in \mathbb{R}^{15,311}$) passes through a cell-type-specific 2-layer MLP encoder (hidden dimension 256, GELU nonlinearity, dropout 0.2) producing seven context embeddings $\{\mathbf{h}_{i,c}\}_{c \in \mathcal{C}}$. A 2-layer cross-cell-type Transformer encoder (8 attention heads, $4\times$ feedforward expansion, dropout 0.2) integrates multicellular interactions across the seven context tokens, combined with *APOE* genotype features (both allele-dose and genotype indicators) and routed into dedicated clinical and quantitative-pathology prediction heads with per-cell-type attribution gates. Training minimizes a weighted multi-task objective combining masked binary cross-entropy (clinical AD, weight 1.0) and masked Huber loss (quantitative pathology burden, $\beta = 0.1$, weight 0.5) across 5 donor-stratified folds using SGD (learning rate $10^{-3}$, momentum 0.9, weight decay 0.01, cosine schedule with 10% linear warmup, batch size 24, gradient norm clip 1.0, early-stopping patience 12, max 80 epochs, mixed precision, seed `20260930`). Out-of-fold validation achieves mean-fold clinical AUROC 0.8067 (95% CI $[0.7870, 0.8273]$), pooled OOF clinical AUROC 0.8014, and pathology Spearman $\rho = 0.6203$. A 4-member deep ensemble (`RN2_ens4`) averages standardized clinical and pathology input gradients across the reference model and three independent random-seed builders. *No EHR drug-outcome, pTau-screen, or CRISPRi label is ever used in `RescueNet v2` training.*

### S3 Proof of Proposition 1 and Linearized vs. Exact Geneformer V2 Token Deletion Formulas

**Complete proof of Proposition 1 (Stage 2 forward-consistent attribution theory).**

*Proof.* Work in the covariate-residualized subspace (replacing $\mathbf{x}_c$ and $y$ by their orthogonal projections onto $\mathrm{span}(\mathbf{u})^\perp$, preserving $\mathbf{x}_c = \mathbf{a}_c y + \boldsymbol{\epsilon}_c$ with $\mathbb{E}[y] = 0$, $\mathrm{Var}(y) = \sigma_y^2$, $\mathbb{E}[\boldsymbol{\epsilon}_c \mid y] = \mathbf{0}$, and $\boldsymbol{\Sigma}_{X,c} = \sigma_y^2 \mathbf{a}_c \mathbf{a}_c^\top + \boldsymbol{\Sigma}_{\epsilon,c}$).

**(a)** *Low-rank Rashomon directional amplification.* Subtracting $(\mathbf{\Sigma}_{X,c} + \gamma \mathbf{I})\mathbf{v}_\gamma = \sigma_y^2 \mathbf{a}_c$ from $(\mathbf{\Sigma}_{X,c} + \Delta\mathbf{\Sigma} + \gamma \mathbf{I})(\mathbf{v}_\gamma + \Delta\mathbf{v}) = \sigma_y^2 \mathbf{a}_c + \Delta\mathbf{c}$ and expanding to first order gives $\Delta\mathbf{v} = (\mathbf{\Sigma}_{X,c} + \gamma \mathbf{I})^{-1}(\Delta\mathbf{c} - \Delta\mathbf{\Sigma}\mathbf{v}_\gamma) + O(\|\Delta\|^2)$. Projecting onto any unit eigenpair $(\lambda_k, \mathbf{u}_k)$ of $\mathbf{\Sigma}_{X,c}$ yields $\mathbf{u}_k^\top \Delta\mathbf{v} = (\lambda_k + \gamma)^{-1}\mathbf{u}_k^\top(\Delta\mathbf{c} - \Delta\mathbf{\Sigma}\mathbf{v}_\gamma) + O(\|\Delta\|^2)$, whereas out-of-sample prediction-shift MSE (the variance term of expected excess MSE for zero-mean perturbations) scales as $\mathbb{E}_{\mathbf{x}}[((\hat{\mathbf{v}}_\gamma - \mathbf{v}_\gamma)^\top \mathbf{x}_c)^2] = \Delta\mathbf{v}^\top \mathbf{\Sigma}_{X,c}\Delta\mathbf{v} = \sum_k \frac{\lambda_k}{(\lambda_k+\gamma)^2}[\mathbf{u}_k^\top(\Delta\mathbf{c} - \Delta\mathbf{\Sigma}\mathbf{v}_\gamma)]^2 + O(\|\Delta\|^3)$. When $r_{\text{eff}} \ll d$ and $\gamma \ll \lambda_1$, perturbations along the $d - r_{\text{eff}}$ tail modes ($\lambda_k \ll \lambda_1$) are amplified by $(\lambda_k + \gamma)^{-1}$ in parameter space while remaining invisible in predictive risk; raising $\gamma$ contracts tail error at rate $O(\gamma^{-1})$.

**(b)** *Backward suppressor sign-flip and exact finite-$\gamma$ Haufe elimination.* Setting $\mathbf{M}_\gamma = \mathbf{\Sigma}_{\epsilon,c} + \gamma \mathbf{I} \succ 0$ and applying Sherman–Morrison gives $\mathbf{v}_\gamma = \kappa_\gamma \mathbf{M}_\gamma^{-1}\mathbf{a}_c$ with $\kappa_\gamma = \sigma_y^2/(1 + \sigma_y^2 \mathbf{a}_c^\top \mathbf{M}_\gamma^{-1}\mathbf{a}_c) > 0$. For $\mathbf{a}_c = (1, 0)^\top$ and equicorrelated noise $(\mathbf{\Sigma}_{\epsilon,c})_{12} = \rho \in (0, 1)$, coordinate 2 receives $v_{\gamma,2} = -\kappa_\gamma \rho/[(1 + \gamma)^2 - \rho^2] < 0$ for every $\gamma \geq 0$ despite $a_{c,2} = 0$. Rearranging $(\mathbf{\Sigma}_{X,c} + \gamma \mathbf{I})\mathbf{v}_\gamma = \sigma_y^2 \mathbf{a}_c$ yields the exact finite-$\gamma$ identity $\mathbf{\Sigma}_{X,c}\mathbf{v}_\gamma = \sigma_y^2 \mathbf{a}_c - \gamma \mathbf{v}_\gamma$, whence $v_{\gamma,g}(\mathbf{\Sigma}_{X,c}\mathbf{v}_\gamma)_g = \sigma_y^2(a_{c,g}v_{\gamma,g}) - \gamma v_{\gamma,g}^2$. Whenever $v_{\gamma,g} \neq 0$ and either $a_{c,g} = 0$ (pure suppressor) or $a_{c,g}v_{\gamma,g} < 0$ (sign-flipped active gene), the right-hand side is strictly negative ($\leq -\gamma v_{\gamma,g}^2 < 0$) for every $\gamma > 0$. Thus $v_{\gamma,g}$ and $(\mathbf{\Sigma}_{X,c}\mathbf{v}_\gamma)_g$ have strictly opposite signs, so sign-concordance gating eliminates 100% of both failure modes at every finite $\gamma > 0$.

**(c)** *Unbiased cross-context `LOCtO` forward recovery.* For any linear cross-context score $\hat{y}^{(-c)} = \sum_{c' \neq c} \alpha_{c'} \hat{\mathbf{v}}_{c'}^\top \mathbf{x}_{c'}$ with $\eta_{-c} = \sum_{c' \neq c} \alpha_{c'} \hat{\mathbf{v}}_{c'}^\top \mathbf{a}_{c'} > 0$, substituting $\mathbf{x}_{c'} = \mathbf{a}_{c'} y + \mathbf{B}_{c'}\mathbf{u} + \boldsymbol{\epsilon}_{c'}$ under conditional cross-context noise independence ($\operatorname{Cov}(\boldsymbol{\epsilon}_c, \boldsymbol{\epsilon}_{c'} \mid y, \mathbf{u}) = \mathbf{0}$ for $c' \neq c$) eliminates all cross-noise terms: $\operatorname{Cov}(\mathbf{x}_c, \hat{y}^{(-c)} \mid \mathbf{u}) = \sigma_{y|\mathbf{u}}^2 \eta_{-c}\mathbf{a}_c$. Hence the forward OLS slope equals $\sigma_{y|\mathbf{u}}^2 \eta_{-c}\mathbf{a}_c / \operatorname{Var}(\hat{y}^{(-c)} \mid \mathbf{u}) \propto \mathbf{a}_c$ for *any* finite-sample or Rashomon-perturbed probes $\hat{\mathbf{v}}_{c'}$. By contrast, same-context projection gives $\operatorname{Cov}(\mathbf{x}_c, \hat{\mathbf{v}}_c^\top \mathbf{x}_c \mid \mathbf{u}) = \sigma_{y|\mathbf{u}}^2(\hat{\mathbf{v}}_c^\top \mathbf{a}_c)\mathbf{a}_c + \mathbf{\Sigma}_{\epsilon,c}\hat{\mathbf{v}}_c$, leaking correlated within-context noise $\mathbf{\Sigma}_{\epsilon,c}\hat{\mathbf{v}}_c$.

□

**Linearized (frozen-attention) leave-one-token-out deletion.** Let $\mathbf{h}_1, \ldots, \mathbf{h}_L \in \mathbb{R}^{768}$ denote the penultimate-layer (layer $-2$) hidden states from a single forward pass of 12-layer Geneformer V2 (`gf-12L-95M-i4096`) over the $L$ non-special gene tokens of an AD nucleus, with mean $\bar{\mathbf{h}} = \frac{1}{L}\sum_{j=1}^{L} \mathbf{h}_j$ and L2-normalized embedding $\mathbf{z}_{\text{base}} = \bar{\mathbf{h}}/\|\bar{\mathbf{h}}\|_2$. To avoid running $L$ transformer forward passes per cell, linearized deletion drops token $g$'s frozen hidden vector $\mathbf{h}_g$ without recomputing 12-layer self-attention:

$$\tilde{\mathbf{h}}^{(-g)} = \frac{L\,\bar{\mathbf{h}} - \mathbf{h}_g}{L - 1}, \qquad \mathbf{z}_{\text{lin}}^{(-g)} = \frac{\tilde{\mathbf{h}}^{(-g)}}{\|\tilde{\mathbf{h}}^{(-g)}\|_2}, \qquad \Delta\mathbf{z}_{\text{lin}}^{(-g)} = \mathbf{z}_{\text{lin}}^{(-g)} - \mathbf{z}_{\text{base}}, \tag{S1}$$

and scores each gene by projecting the shift onto the negative unit disease axis $-\hat{\mathbf{v}}_c$: $s_{\text{lin}}(g, c) = -\hat{\mathbf{v}}_c^\top \Delta\mathbf{z}_{\text{lin}}^{(-g)}$.

**Exact 12-layer deletion audit protocol ($18{,}990$ cell–gene pairs).** For each of the seven cortical cell types, we sampled 96 AD nuclei (672 nuclei total, seed `20260625`) and selected 60 expressed genes per cell type (the top 30 genes by cell presence among genes detected in $\geq 5$ sampled cells plus 30 genes evenly spaced across the remaining prevalence spectrum), yielding $18{,}990$ valid cell–gene pairs where token $g$ was present in cell $i$. For every pair, we physically excised token $g$ from the input rank-value token sequence, re-executed the full 12-layer Geneformer V2 forward pass on an NVIDIA H100 GPU to obtain $\mathbf{z}_{\text{exact}}^{(-g)}$ and $\Delta\mathbf{z}_{\text{exact}}^{(-g)} = \mathbf{z}_{\text{exact}}^{(-g)} - \mathbf{z}_{\text{base}}$, and measured cosine similarity $\cos(\Delta\mathbf{z}_{\text{exact}}^{(-g)}, \Delta\mathbf{z}_{\text{lin}}^{(-g)})$, L2 norm ratio $\|\Delta\mathbf{z}_{\text{exact}}^{(-g)}\|_2/\|\Delta\mathbf{z}_{\text{lin}}^{(-g)}\|_2$, and gene-magnitude ($|s|$) Spearman $\rho$ across disease axes (Table S4).

### S4 Stage 1–3 Model Definitions, Cell-Type Priors, and Scoring Kernels

To ensure full reproducibility across every comparator reported in the main text and figures, we specify each model and aggregation kernel explicitly:

- **`JM-SHC` (Joint Multicellular Stability-Selected Haufe-Concordant):** Pure-molecular (zero demographics) 250-fold ($50 \times 5$ repeated stratified CV) ensemble trained jointly on clinical AD ($n = 792$) and continuous pathology ($n = 781$). Within each fold, per-cell-type expression is fold-centered, restricted to top-$k \in \{100, 200\}$ stability-selected genes ($C = 0.01$ L2 logistic/ridge probes), filtered for Haufe forward sign concordance, and fused by a donor-level meta-gate.

- **`Raw427_MCSC`:** 50-repeat stability-selected consensus linear model trained on raw pseudobulk expression in the $N = 427$ *APOE4*-carrier stratum, retaining genes selected across repeats with consistent sign.

- **`Deconf_MT_HC`:** Heavy-L2 Ridge ($\alpha = 10^4$) trained on cohort-, sex-, and age-residualized 792-donor pseudobulk expression predicting the standardized multi-task clinical+pathology target $y_i^{\text{MT}} = \frac{1}{2}(z_i^{\text{clin}} + z_i^{\text{path}})$ (falling back to $z_i^{\text{clin}}$ where pathology is missing), followed by Haufe forward sign concordance.

- **`F1` vs. `F2` (top-50 nDCG sensitivity pair):** Two strongly correlated ($r = 0.923$–$0.942$ across 1,089 drug scores) deconfounded Ridge models fit on the same 792-donor multi-task target: `F1` fits separate per-cell-type Ridge models ($\alpha = 10^4$), whereas `F2` fits a single joint 7-cell-type concatenated Ridge model ($\alpha = 7 \times 10^4$).

- **Haufe concordance ablations:** Let $\bar{g}_{g,c}$ denote the standardized mean `RescueNet v2` multi-task input gradient, $t_{g,c}^{\text{fwd}}$ the covariate-adjusted forward OLS $t$-statistic of $x_{i,c,g}$ on $y_i^{\text{MT}}$ (adjusting for cohort, age, sex, and *APOE4* dose), and $\mathbb{I}_{g,c} = \mathbb{I}[\text{sgn}(\bar{g}_{g,c}) = \text{sgn}(t_{g,c}^{\text{fwd}})]$ the forward sign-concordance indicator. We evaluate six variants: `RN2_MT_UNFILT` ($\bar{g}_{g,c}$), `grad` ($\mathbb{I}_{g,c}\bar{g}_{g,c}$), `t_only` ($\mathbb{I}_{g,c}t_{g,c}^{\text{fwd}}$), `geom` ($\mathbb{I}_{g,c}\,\text{sgn}(\bar{g}_{g,c})\sqrt{|\bar{g}_{g,c}||t_{g,c}^{\text{fwd}}|}$), `RN2_Clin_HC` (clinical-head geometric concordance against the clinical-only forward $t$-statistic), and `HaufeT_MT792_pure` ($t_{g,c}^{\text{fwd}}$ without gradient filtering).

- **`GF_LOCtO_MetaZ` vs. `Raw_LOCtO_MetaZ`:** Identical leave-one-cell-type-out meta-analysis pipeline (Main Eq. 2) differing only in the Stage 1 OOF context scorer: 768-d Geneformer V2 L2 logistic regression ($C = 10^{-3}$) for `GF_LOCtO` vs. raw pseudobulk L2 logistic regression ($C = 10^{-4}$) for `Raw_LOCtO`. Under age+sex adjustment and unweighted logistic probes (Main Fig. 4a), four-cohort pairwise gene-weight Spearman reaches $0.4798$ (`GF_clin_LOCtO`); adding *APOE4* dose and class balancing yields $0.4672$ (`GF_LOCtO`) vs. $0.4267$ (`Raw_LOCtO`). For neuronal CRISPRi screens, `Neu` averages standardized `Exc` and `Inh` weights; non-neuronal negative controls use `Mic`, `Ast`, and `Oli` weights directly.

- **Cell-type prior weights $\pi_c$:** Three pre-specified priors are evaluated:

$$
\begin{aligned}
\boldsymbol{\pi}_{\text{S1-path}} &= \{\text{Ast}: 0.170,\ \text{Exc}: 0.159,\ \text{Inh}: 0.133,\ \text{Mic}: 0.157, \\
&\quad\ \text{Oli}: 0.131,\ \text{Opc}: 0.140,\ \text{Vas}: 0.110\}, \\
\boldsymbol{\pi}_{\text{legacy}} &= \{\text{Mic}: 0.25,\ \text{Ast}: 0.20,\ \text{Exc}: 0.15,\ \text{Oli}: 0.15, \\
&\quad\ \text{Opc}: 0.10,\ \text{Inh}: 0.10,\ \text{Vas}: 0.05\}, \\
\boldsymbol{\pi}_{\text{unif}} &= \{c : 1/7 \text{ for all } c \in \mathcal{C}\}.
\end{aligned}
\tag{S2}
$$

- **Reliability-weighted dot product (`dot_rel`) and CLUE WTCS zero-gating:** In addition to cosine reversal and WTCS, `dot_rel` scales the raw negative dot product $-\sum_c \pi_c \mathbf{z}_d^\top \mathbf{w}_c$ by the LINCS replicate-count reliability factor $\sqrt{n_{\text{sigs},d}/(n_{\text{sigs},d} + 10)}$. In the official CLUE Touchstone replay (Subramanian et al., 2017), $\text{WTCS}_{d,c}$ equals $\frac{1}{2}(\text{ES}^+ - \text{ES}^-)$ when $\text{sgn}(\text{ES}^+) \neq \text{sgn}(\text{ES}^-)$ and is gated to $0$ whenever $\text{sgn}(\text{ES}^+) = \text{sgn}(\text{ES}^-)$.

### S5 EHR Cohort Design, Therapeutic Domains, and Statistical Testing

**EHR outcome benchmark ($n = 316$ covered compounds).** Among the 1,089 repurposable LINCS L1000 compounds, 316 have sufficient longitudinal prescription exposure in an anonymized multi-hospital academic health system EHR to estimate propensity-score-matched Fine–Gray competing-risk sub-distribution hazard ratios ($\mathrm{sHR}$) for incident AD dementia (Fine and Gray, 1999; Ho et al., 2011), treating all-cause mortality as a competing risk and matching on age, sex, race/ethnicity, baseline comorbidities, and healthcare utilization. Across the 316 drugs, 105 show nominally protective associations ($\mathrm{sHR} < 1, p < 0.05$), 25 show elevated risk ($\mathrm{sHR} > 1, p < 0.05$), and 186 are neutral ($p \geq 0.05$). Stratifying by curated therapeutic indication yields: **neuro-psychiatric** ($n = 115$: 33 prot, 22 risk, 60 neut), **cardiovascular-renal** ($n = 103$: 36 prot, 2 risk, 65 neut), **oncology** ($n = 95$: 34 prot, 1 risk, 60 neut), and 3 unmapped non-oncology drugs (2 prot, 0 risk, 1 neut). Excluding all 95 oncology drugs defines the **non-oncology sensitivity set** ($n = 221$: 71 prot, 24 risk, 126 neut; $n = 95$ sharp Prot-vs.-Risk). Notably, $22/24$ ($92\%$) of non-oncology risk drugs fall in the neuro-psychiatric domain; because neuro-psychiatric prescriptions in observational dementia EHRs are susceptible to protopathic (prodromal reverse-causation) bias, sharp Prot-vs.-Risk metrics must be interpreted alongside full-cohort, per-domain, and experimental tau-assay validation.

**Statistical testing, multiple-testing control, and zero-drug-name policy.** All paired model comparisons use 5,000-resample paired compound bootstraps reporting two-sided $p$-values and percentile $95\%$ CIs. Multiple-testing adjustment across the 7 CRISPRi screens and across pTau candidate screens uses Benjamini–Hochberg false discovery rate (BH-FDR) (Benjamini and Hochberg, 1995). Top-50 ranking interpretability uses top-level mechanism-of-action (MOA) annotations from the Broad Drug Repurposing Hub (Corsello et al., 2017) strictly aggregated by class; individual drug names are withheld throughout the manuscript and supplement to avoid premature clinical interpretation of unvalidated repurposing hypotheses.

### S6 Compute Resources, Reference Code Release, and Software Reproducibility

A self-contained reference Python archive (`rescuenet_code.zip`, excluding EHR labels and individual drug names) implements Stages 1–4 across four modular files (Stage 1 OOF pooling, Stage 2 `LOCtO` and Haufe concordance, Stage 3 dual-Ridge/kernel translation and CLUE-gated WTCS scoring, and Stage 4 paired bootstrap and BH-FDR statistics) together with seven automated `pytest` unit tests (7/7 passing in 3.1 s on CPU) verifying OOF standardization, Proposition 1(a)–(c), primal–dual Ridge equivalence, and WTCS rescue ($+1.0000$) vs. mimic ($-1.0000$) sign calibration. All CPU analyses—covering Stage 1 CV and 5-cohort LOCO, 5-scFM Stage 2 audits, `LOCtO` meta-analysis, Haufe concordance, zero-overlap `RN2_Clean792` 5-fold retraining, 10,174-BING linear and nonlinear translation, supervised linear CV baselines, and 5,000-resample paired bootstraps—complete in under 25 minutes total on a single standard CPU workstation (16–32 cores, 64 GB RAM). The Stage 2 GPU audit (140,999 AD nuclei $\times$ 9 linearized deletion axes plus 18,990 exact 12-layer Geneformer V2 forward-pass deletions) executed on a single NVIDIA H100 80 GB GPU in 14 minutes total ($38.4$–$95.7$ seconds per cell type for exact 12-layer deletions).

### Supplementary Tables

Table S2: **Stage 1 non-transcriptomic baselines (*APOE4* dose and demographics alone) and full per-cohort 5-cohort LOCO AUROC on the primary curated $n = 1{,}459$ complete seven-cell-type donors (OOF-standardized heads, $C_{\text{gate}} = 0.1$, matching Main Table 1).** `Lau` ($n = 19$: 10 AD mean age 74.8 yr vs. 9 ctrl mean age 85.4 yr) exhibits an inverted age gradient and small-sample variance. Without OOF head standardization, pooled LOCO drops to 0.530.

| Model | Design | CV All | NPS (1,011) | Mathys (289) | SEA (84) | Mayo (56) | Lau* (19) | LOCO DW | LOCO UW |
|---|---|---|---|---|---|---|---|---|---|
| APOE4 dose only | Non-mol. | 0.623 | — | — | — | — | — | 0.626 | 0.619 |
| Demo + APOE4 dose | Non-mol. | 0.729 | — | — | — | — | — | 0.710 | 0.607 |
| GF V2 ($C = 0.1$) | True strat. | 0.789 | 0.730 | 0.731 | 0.755 | 0.524 | 0.333 | 0.718 | 0.614 |
| GF V2 ($C = 0.1$) | Blind | 0.795 | 0.725 | 0.698 | 0.862 | 0.499 | 0.456 | 0.715 | 0.648 |
| GF V2 ($C = 0.1$) | Dose | 0.816 | 0.767 | 0.730 | 0.831 | 0.519 | 0.500 | 0.750 | 0.669 |
| Raw ($C = 10^{-4}$) | True strat. | 0.821 | 0.762 | 0.796 | 0.849 | 0.628 | **0.522** | 0.766 | 0.712 |
| Raw ($C = 10^{-4}$) | Blind | 0.828 | 0.775 | 0.807 | **0.882** | 0.644 | 0.400 | 0.777 | 0.701 |
| **Raw ($C = 10^{-4}$)** | **Dose** | **0.842** | 0.803 | **0.821** | 0.865 | **0.649** | **0.522** | **0.801** | **0.732** |
| Raw + GF V2 | True strat. | 0.814 | 0.756 | 0.788 | 0.820 | 0.596 | 0.378 | 0.755 | 0.668 |
| Raw + GF V2 | Blind | 0.822 | 0.772 | 0.773 | 0.881 | 0.584 | 0.394 | 0.766 | 0.681 |
| **Raw + GF V2** | **Dose** | 0.838 | **0.806** | 0.792 | 0.852 | 0.588 | 0.478 | 0.793 | 0.703 |

Table S3: **Clean sex-stratified disease-axis transfer across all seven cortical cell types on the 792-donor registry (Geneformer V2 768-d embeddings).** Cross-sex axis cosines match within-sex split-half cosines, confirming symmetric out-of-sex transfer.

| Cell Type | $n_{\text{female}}/n_{\text{male}}$ | Cross-Sex Cos | Within-Sex Cos (± SD) | Transfer F→M | Transfer M→F |
|---|---|---|---|---|---|
| Ast | 414/378 | 0.156 | $0.095 \pm 0.043$ | 0.729 | 0.747 |
| Exc | 414/378 | 0.029 | $0.053 \pm 0.032$ | 0.675 | 0.703 |
| Inh | 409/377 | 0.040 | $0.042 \pm 0.028$ | 0.637 | 0.642 |
| Mic | 414/375 | 0.124 | $0.076 \pm 0.038$ | 0.691 | 0.724 |
| Oli | 414/378 | 0.035 | $0.081 \pm 0.042$ | 0.670 | 0.672 |
| Opc | 414/378 | 0.083 | $0.094 \pm 0.069$ | 0.654 | 0.648 |
| Vas | 387/364 | 0.100 | $0.090 \pm 0.039$ | 0.652 | 0.671 |

Table S4: **Per-cell-type spectral effective rank (792 donors) and exact vs. linearized 12-layer Geneformer V2 deletion audit (18,990 cell–gene pairs across 672 AD cells).**

| Cell Type | Eff. Rank (768-d) | Top-20 PC Var. (%) | Pairs Tested | Mean 768-d Shift Cos | Median Norm Ratio ($\lVert\Delta_{ex}\rVert/\lVert\Delta_{lin}\rVert$) | Gene $\lvert s\rvert\ \rho$ (`C=0.1`) | Gene $\lvert s\rvert\ \rho$ (`C=1e-3`) |
| --- | --- | --- | --- | --- | --- | --- | --- |
| Ast | 10.11 | 94.7 | 2,858 | 0.119 | $6.00\times$ | +0.177 | −0.104 |
| Exc | 11.37 | 94.0 | 2,975 | 0.074 | $\mathbf{62.62}\times$ | +0.159 | −0.018 |
| Inh | 10.93 | 93.4 | 2,558 | 0.082 | $7.41\times$ | +0.127 | +0.026 |
| Mic | 12.37 | 92.9 | 2,002 | 0.152 | $4.21\times$ | −0.071 | −0.013 |
| Oli | 9.31 | 95.4 | 3,132 | 0.161 | $5.03\times$ | +0.336 | +0.265 |
| Opc | 9.31 | 95.6 | 3,207 | 0.118 | $5.72\times$ | −0.138 | +0.188 |
| Vas | 13.88 | 92.0 | 2,258 | 0.148 | $4.25\times$ | −0.135 | −0.066 |
| **Mean / Med.** | **11.04** | **94.0** | **18,990** | **0.122** | $\mathbf{5.72}\times$ | **+0.065** | **+0.040** |
| **Donor-Stratified LOCO-OOF Regularization Sweep (672 AD Cells: 48 PsychAD + 48 Non-PsychAD / Cell Type)** | | | | | | | |
| LOCO Axis | Axis Cos | CC $s\ \rho$ | CC $\lvert s\rvert\ \rho$ | vs. Base $\lvert s\rvert$ | Fixed-Axis Ref. | CC $s\ \rho$ | CC $\lvert s\rvert\ \rho$ |
| `LOCO C=0.1` | 0.068 | 0.423 | 0.112 | 0.646 | `Base C=0.1` | 0.953 | 0.849 |
| `LOCO C=1e-2` | 0.130 | 0.516 | 0.174 | 0.464 | `Ridge C=1e-3` | 0.939 | 0.817 |
| `LOCO C=1e-3` | 0.247 | 0.604 | 0.266 | 0.165 | `Ridge C=1e-4` | 0.932 | 0.808 |
| `LOCO C=1e-4` | 0.353 | 0.663 | **0.314** | 0.074 | `Centroid diff` | 0.796 | 0.574 |
| `LOCO PCA-20` | 0.190 | 0.456 | 0.157 | 0.033 | *Even extreme L2 caps LOCO* $\lvert s\rvert \leq 0.314$ | | |
| `LOCO Centroid` | 0.476 | 0.519 | 0.259 | 0.013 | *and diverges from Base (*$\lvert s\rvert\ \rho = 0.013$*)* | | |

Table S5: **Complete Stage 2 CRISPRi tau-modifier audit across all 7 human iPSC neuron screens (Samelson et al., 2026) on the primary curated registry ($n = 1{,}504$, matching Main Table 2).** Expression adjustment regresses hit status on standardized $|w_g|$ plus neuronal mean log CPM, $(\text{mean} \log \text{CPM})^2$, and detection rate. Under continuous expression adjustment, $0/7$ screens survive two-sided BH-FDR $< 0.05$ ($5/7$ at $q = 0.097$ for `GF_LOCtO_Neu`), while neuronal `LOCtO` retains $7/7$ positive slopes (mean $z = +1.79$) vs. negative/null non-neuronal controls (`Mic` $-1.06$, `Oli` $-0.74$, `Ast` $+0.13$) and `BASE_DEG_Neu` ($-1.29$).

| Model / Context (Stage 2 Weights, $n = 1{,}504$) | GW (13k) | WT T22 | WT Tau | V337 Tau | V337 M204 | V337 TOC1 | V337 T22 | Mean AUC | Raw / FDR $p < 0.05$ | Mean Expr-Adj $z$ ($z > 0$ / 7) |
| --- | --- | --- | --- | --- | --- | --- | --- | --- | --- | --- |
| **`GF_LOCtO_Neu`** | **0.549** | **0.554** | **0.546** | **0.560** | **0.557** | **0.555** | 0.521 | **0.549** | **6/7 / 6/7** | **+1.79** (7/7) |
| **`GF_LOCtO_Exc`** | **0.535** | **0.540** | **0.551** | **0.540** | **0.551** | **0.536** | 0.520 | 0.539 | **6/7 / 6/7** | +1.39 (7/7) |
| `Raw_LOCtO_Neu` | **0.539** | **0.555** | **0.547** | **0.557** | **0.548** | **0.549** | 0.516 | 0.545 | **6/7 / 6/7** | +1.52 (7/7) |
| `BASE_DEG_Neu` | 0.478 | 0.481 | 0.495 | 0.476 | 0.520 | 0.505 | 0.479 | 0.490 | 0/7 / 0/7 | −1.29 (0/7) |
| *`GF_LOCtO_Mic` (neg. ctrl)* | 0.511 | 0.504 | 0.505 | 0.512 | 0.487 | 0.501 | 0.507 | 0.504 | 0/7 / 0/7 | −1.06 (0/7) |
| *`GF_LOCtO_Ast` (neg. ctrl)* | 0.501 | 0.500 | 0.490 | 0.527 | 0.506 | 0.523 | 0.513 | 0.508 | 0/7 / 0/7 | +0.13 (4/7) |
| *`GF_LOCtO_Oli` (neg. ctrl)* | **0.520** | 0.503 | 0.494 | 0.460 | 0.490 | 0.481 | 0.476 | 0.489 | 1/7 / 0/7 | −0.74 (1/7) |

Table S6: **Complete Stage 3–4 EHR therapeutic-domain sensitivity, Haufe component ablation, matched Touchstone-226/90 paired bootstraps vs. Official CMap, and pTau correlation (Cancer 10k-BING cosine, `s1_path_prior`).** Top block: **primary curated registry** ($N = 1{,}906$); bold indicates best within the primary curated block. Bottom block: secondary ($N = 792$) and legacy uncurated ($N = 2{,}082$) references. $^{\S}$Raw pTau $p$-values (all nonsignificant).

| Method<br>(10k Cosine, S1-path) | AUC<br>316 | Prot/R<br>(130) | Non-Onc<br>(221) | Non-Onc<br>PR (95) | Neuro<br>(115) | Cardio<br>(103) | Onc.<br>(95) | TS-226<br>AUC | TS-90 PR<br>($p$ vs CMap) | pTau $\rho$<br>($p^{\S}$ / $q_{\mathrm{BH}}$) |
|---|---|---|---|---|---|---|---|---|---|---|
| **Primary Curated Registry ($N = 1{,}906$, zero Rush `R*` / unknown-*APOE*)** | | | | | | | | | | |
| `RN2_San12_UNFILT` | 0.494 | 0.461 | 0.538 | 0.521 | 0.555 | 0.527 | 0.401 | 0.518 | 0.475 (0.437) | $+0.068\ (0.54^{\S})$ |
| `RN2_San_HC_grad` | 0.508 | 0.527 | 0.552 | 0.599 | 0.566 | 0.523 | 0.407 | 0.535 | 0.532 (0.840) | $+0.050\ (0.65^{\S})$ |
| `RN2_San_HC_t_only` | **0.574** | 0.645 | 0.604 | 0.670 | **0.639** | 0.561 | **0.509** | **0.585** | 0.638 (0.244) | $+0.022\ (0.84^{\S})$ |
| **`RN2_San12_HC_geom`** | 0.570 | **0.673** | 0.603 | **0.713** | 0.626 | 0.566 | 0.504 | **0.585** | **0.671** (0.112) | $-0.012\ (0.91^{\S})$ |
| `SAN_forward_t_pure` | 0.562 | 0.627 | 0.592 | 0.657 | 0.632 | 0.538 | 0.505 | 0.570 | 0.613 (0.411) | $+0.019\ (0.86^{\S})$ |
| `SAN_Raw_LOCtO` | 0.573 | 0.628 | **0.605** | 0.655 | 0.634 | 0.574 | 0.502 | 0.583 | — | $-0.016\ (0.89^{\S})$ |
| `SAN_GF_LOCtO` | 0.564 | 0.605 | 0.600 | 0.628 | 0.605 | **0.590** | 0.485 | — | — | — |
| *Secondary-Registry ($N = 792$) and Legacy Uncurated ($N = 2{,}082$) Reference Rows* | | | | | | | | | | |
| `RN2_Clean792_UNF` | 0.546 | 0.510 | 0.568 | 0.533 | — | — | — | 0.556 | 0.491 (0.563) | $+0.048\ (0.66^{\S})$ |
| `RN2_Clean792_geom` | 0.543 | $0.672^{*}$ | 0.570 | $0.691^{*}$ | — | — | — | 0.530 | 0.611 (0.458) | $+0.050\ (0.65^{\S})$ |
| `Deconf_MT_HC` (792) | 0.554 | 0.703 | — | — | — | — | — | — | — | — |
| `HaufeT_MT792_pure` | 0.571 | 0.685 | 0.589 | 0.696 | 0.671 | 0.485 | 0.527 | 0.574 | 0.645 (0.300) | $+0.024\ (0.97)$ |
| `RN2_MT_HC_geom` (2082, unsan.) | 0.569 | 0.742 | 0.587 | 0.748 | 0.623 | 0.535 | 0.527 | 0.588 | $0.736^{*}$ (0.033) | $+0.107\ (0.84)$ |
| `BASE_DEG_log2FC` | 0.542 | 0.637 | 0.538 | 0.603 | 0.540 | 0.513 | 0.531 | 0.532 | 0.606 (0.509) | $+0.090\ (0.84)$ |
| `BASE_Uniform` | 0.565 | 0.684 | 0.570 | 0.675 | 0.661 | 0.475 | 0.554 | 0.554 | 0.675 (0.135) | $+0.050\ (0.97)$ |
| `BASE_Heuristic` | 0.573 | 0.633 | 0.580 | 0.633 | 0.676 | 0.461 | 0.559 | 0.574 | 0.678 (0.166) | $+0.020\ (0.97)$ |
| *Official CMap (TS)* | — | — | — | — | — | — | — | *0.556* | *0.552 (ref)* | — |

Table S7: **Left: Full 10,174-BING neural/glial-line translation across all five scoring spaces (uniform prior, cosine). Right: Expanded directly EHR-supervised linear L1000 CV baselines ($10 \times 5$ stratified CV, best $C \in \{10^{-4} \ldots 1\}$).** On every sharp contrast (Prot/Risk $n = 130$, Non-Onc $n = 221$, Non-Onc PR $n = 95$), zero-supervision RescueNet exceeds every directly supervised linear L1000 baseline.

| **10,174-BING Translated Spaces (Uniform, Cos)** | | | | | **Directly EHR-Supervised Linear CV ($10 \times 5$)** | | | | |
|---|---|---|---|---|---|---|---|---|---|
| Space<br>(10k-BING) | Method<br>(top-150) | AUC<br>316 | P/R<br>130 | pTau<br>$\rho$ | Features<br>(L1000) | Full<br>316 | P/R<br>130 | Non-Onc<br>(221) | Non-Onc<br>PR (95) |
| `PRED_NEU` | `RN2_MT_HC` | 0.480 | 0.503 | $-0.108$ | `10k_BING` | $.539 \pm .06$ | $\mathbf{.682 \pm .12}$ | $.566 \pm .09$ | $.634 \pm .12$ |
| `PRED_NEU` | `RN2_ens4` | 0.483 | 0.523 | $-0.109$ | `978_LM` | $.499 \pm .06$ | $.666 \pm .12$ | $.506 \pm .09$ | $\mathbf{.663 \pm .10}$ |
| `PRED_NEU` | `BASE_Unif` | 0.542 | 0.549 | $-0.078$ | `PCA_50` | $.515 \pm .08$ | $.674 \pm .12$ | $.506 \pm .09$ | $.618 \pm .14$ |
| `PRED_GI1` | `RN2_ens4` | 0.509 | 0.508 | $\mathbf{+0.237}^{*}$ | `Hallmark_50` | $\mathbf{.579 \pm .06}$ | $.673 \pm .12$ | $\mathbf{.569 \pm .07}$ | $.642 \pm .12$ |
| `PRED_GI1` | `RN2_MT_HC` | 0.512 | 0.514 | $+0.225^{*}$ | *Zero-supervision reference (Cancer 10k Cos):* | | | | |
| `PRED_NPC` | `Raw427_MCSC` | $\mathbf{0.578}^{*}$ | **0.664** | $-0.177$ | `RN2_MT_HC` | .569 | **.742** | .587 | **.748** |
| `PRED_NPC` | `BASE_Unif` | 0.533 | 0.637 | $-0.036$ | `Raw_LOCtO` | **.583** | .632 | **.614** | .654 |

Table S8: **Top: Official CLUE Touchstone exact replay ($1.37\text{M}$ values) and MSigDB Hallmark (50-pathway) reversal. Bottom: Aggregated top-50 Drug Repurposing Hub MOA-class distribution across Stage 2 methods (ZERO individual drug names).** Naive DEG baselines concentrate heavily in oncology/cytotoxic MOAs ($17/21$–$22$ EHR-covered top-50 slots), whereas Haufe forward-consistent models elevate CNS, vascular, and metabolic MOA classes (estrogen receptor agonists, calcium/sodium channel blockers, ACE inhibitors, PPAR agonists) with zero EHR risk hits in top-50.

| **Official CLUE Exact Replay Audit** | | | | **MSigDB Hallmark (50 Pathways) & Cytotoxic Bias** | | | | |
|---|---|---|---|---|---|---|---|---|
| Stage | $n$ | $r$ | MAE | Method | AUC | P/R | Cyto/50 | NC@50 |
| `mean_ncs` | 802,907 | 0.999974 | $7.3\text{e}{-4}$ | `RN2_UNFILT` | 0.486 | 0.474 | 8 | 0.313 |
| `maxq_cell` | 513,163 | 1.000000 | $4.5\text{e}{-9}$ | `RN2_MT_HC` | 0.532 | 0.694 | 15 | 0.058 |
| `maxq_sum` | 61,586 | 1.000000 | $1.1\text{e}{-8}$ | `RN2_t_only` | — | — | **5** | **0.285** |
| WTCS synthetic rescue: $+1.0000$ | | | | `MetaRE_MT` | **0.555** | **0.716** | 8 | 0.175 |
| WTCS synthetic mimic: $-1.0000$ | | | | `BASE_Uniform` | 0.532 | 0.675 | 26 | 0.000 |
| | | | | `BASE_DEG_log2FC` | 0.522 | 0.663 | 28 | 0.237 |

| **Aggregated Top-50 MOA-Class Composition (Cancer 10k Cosine, S1-path; Zero Individual Drug Names)** | | |
|---|---|---|
| Method | EHR Top-50 (Prot/Risk/Onc) | Top Annotated Drug Repurposing Hub MOA Classes (count in top-50) |
| **`RN2_San12_HC_geom`** | 15 (7/0/3) | Prostanoid rec. ag. (2), $Ca^{2+}$ ch. bl. (2), Estrogen rec. ag. (1), Adenosine rec. ag. (1) |
| `SAN_forward_t_pure` | 13 (3/0/4) | $Ca^{2+}$ ch. bl. (2), Topoisomerase inh. (2), Estrogen rec. ag. (2), Adrenergic ant. (2) |
| `BASE_DEG_log2FC` | 22 (9/0/17) | Topoisomerase inh. (8), HDAC inh. (3), Proteasome inh. (3), Tubulin inh. (2), DNA inh. (2) |
| `BASE_Uniform` | 21 (8/0/17) | Topoisomerase inh. (8), Proteasome inh. (3), HDAC inh. (3), Tubulin inh. (3), JAK inh. (2) |
| `RN2_MT_HC_geom` | 16 (4/0/9) | Topoisomerase inh. (3), HDAC inh. (2), Estrogen rec. ag. (2), $Ca^{2+}$ ch. bl. (2), ACE inh. (1) |
| `RN2_MT_HC_t_only` | 14 (4/0/2) | Estrogen rec. ag. (3), $Ca^{2+}$ ch. bl. (2), $Na^{+}$ ch. bl. (2), PPAR ag. (1), ACE inh. (1) |
| `HaufeT_MT792_pure` | 12 (3/0/3) | Estrogen rec. ag. (3), Topoisomerase inh. (2), $Ca^{2+}$ ch. bl. (2), $Na^{+}$ ch. bl. (2) |
| `GF_LOCtO_exact` | 22 (5/0/17) | Topoisomerase inh. (8), ACE inh. (2), HDAC inh. (2), DHFR inh. (1), $Ca^{2+}$ ch. bl. (1) |

Table S9: **Universal 5-scFM Stage 2 audit and strict $N = 427 \rightarrow 419$ deduplication (removing the 8 cross-study Mathys 2019 ROSMAP duplicates).** CV AUC reports mean per-cell-type standardized linear-probe CV (vs. Main Figure 2c's 7-cell-type donor-gated benchmark). All five frozen scFMs collapse into ultra-low effective ranks ($8.81$–$15.93$, $0.33\%$–$3.11\%$ of $d$), exhibit near-zero cross-cohort axis cosine at $C = 0.1$, and gain $4.2\times$–$16.0\times$ cosine plus higher transfer AUROC at $C = 10^{-4}$ (Proposition 1a). Under cross-context `LOCtO` (Proposition 1c), 4/5 scFMs maintain 7/7 positive expression-adjusted neuronal CRISPRi slopes, with $1.94$–$2.66$-SD neuronal-vs.-microglial specificity gaps on the three largest encoders.

| Encoder | $d$ | CV AUC | Eff. Rank | Top-20 | Transfer AUC | | Cross-Coh. Cos | | `LOCtO` | CRISPRi | Neu vs. Mic |
|---|---|---|---|---|---|---|---|---|---|---|---|
| | | $427 \rightarrow 419$ | (% of $d$) | Var. | $C = 0.1$ | $10^{-4}$ | $C = 0.1$ | $10^{-4}$ | Stab. $\rho$ | AUC | Adj-$z$ Gap |
| **`Geneformer V2`** | 768 | $.705 \rightarrow .701$ | 11.08 (1.44%) | 94.0% | .561 | **.617** | .023 | **.367** | **.425** | **.537** | **+2.66** (7/7) |
| **`TranscriptFormer`** | 2048 | $.718 \rightarrow .715$ | 11.38 (0.56%) | 95.1% | .522 | .587 | .031 | .249 | .405 | .526 | $+1.94$ (7/7) |
| `scGPT continual` | 512 | $.699 \rightarrow .697$ | 15.93 (3.11%) | 90.4% | .541 | .586 | $-.003$ | .251 | .240 | .498 | $+0.68$ (1/7) |
| `scGPT brain` | 512 | $.661 \rightarrow .647$ | **8.81** (1.72%) | 96.3% | .526 | .541 | .035 | .147 | .252 | .523 | $+0.75$ (7/7) |
| **`scFoundation`** | 3072 | $.641 \rightarrow .644$ | 10.10 (**0.33**%) | **97.2**% | .517 | .590 | .026 | .283 | .339 | .529 | $+1.96$ (7/7) |
| `Raw Pseudobulk` | 15311 | $.714 \rightarrow .710$ | — | — | — | — | — | — | .384 | .517 | $-0.61$ (5/7) |

Table S10: **Stage 3 nonlinear cross-lineage translator and CV-predictability gating benchmark (5-fold drug-grouped CV across 10,174 BING genes, zero-shot `RN2_MT_HC`).** RBF/Poly-2 kernels improve 10k profile CV $r$ on `NEU`/`NPC` yet do not repair 10k `PRED_NEU` EHR degradation; restricting the same 10k Linear Ridge to 978 directly measured landmarks (`LM978`) or adding Residual MLP skip connections restores `NEU` EHR, and top-25% OOF predictability gating (`Top25Rel`) lifts `NPC` Prot/Risk by $+0.096$ (`R2Gate`: soft per-gene $r^2$ weighting).

| Lineage | Translator | CV $r$ (10k) | CV $r$ (LM) | $AUC_{316}$ | P/R (130) | Non-Onc PR | TS-90 PR | pTau $\rho$ ($p$) |
|---|---|---|---|---|---|---|---|---|
| `NEU` (2,297) | Direct Copy | 0.0623 | 0.0656 | 0.546 | 0.626 | 0.653 | 0.629 | +0.141 (0.20) |
| | Linear Dual Ridge (10k) | 0.1339 | 0.1477 | 0.480 | 0.503 | 0.532 | 0.572 | −0.108 (0.33) |
| | RBF-Kernel Ridge (10k) | **0.1398** | **0.1550** | 0.481 | 0.495 | 0.542 | 0.536 | −0.122 (0.27) |
| | Poly-2 Kernel Ridge (10k) | 0.1381 | 0.1520 | 0.496 | 0.528 | 0.546 | 0.594 | −0.134 (0.22) |
| | Linear Ridge (`LM978` / `Top25`) | 0.1339 | 0.1477 | **.541**/.497 | **.649**/.570 | **.644**/.576 | .677/.580 | +.063/+.040 |
| | Residual Bottleneck MLP (10k) | 0.0914 | 0.0972 | 0.529 | 0.615 | 0.615 | **0.680** | −0.041 (0.71) |
| `NPC` (1,862) | Linear Dual Ridge (10k) | 0.1679 | 0.1875 | 0.515 | 0.477 | 0.582 | 0.512 | −0.074 (0.50) |
| | RBF / Poly-2 Kernel (10k) | **.1745**/.1734 | **.1976**/.1972 | .527/.523 | .454/.457 | .559/.563 | .508/.511 | −.129/−.131 |
| | Linear Ridge (`Top25Rel` gate) | 0.1679 | 0.1875 | **0.547** | **0.573** | **0.631** | **0.625** | −0.117 (0.29) |
| | Linear Ridge (`LM978` / `R2Gate`) | 0.1679 | 0.1875 | .511/.504 | .479/.432 | .598/.537 | .524/.486 | +.014/−.013 |
| | Residual Bottleneck MLP (10k) | 0.1425 | 0.1520 | 0.504 | 0.474 | 0.567 | 0.500 | +0.063 (0.57) |
| `GI1` (722) | Linear Dual Ridge (10k) | **0.3081** | 0.3414 | 0.512 | 0.514 | 0.552 | 0.479 | $+\mathbf{0.225}^{*}$ (0.039) |
| | RBF / Poly-2 Kernel (10k) | .3059/.3053 | **.3434**/.3427 | .499/.506 | .456/.463 | .465/.492 | .400/.424 | +.192/+.185 |
| | Linear Ridge (`R2Gate` / `Top25`) | 0.3081 | 0.3414 | **.533**/.515 | **.554**/.535 | .588/**.594** | **.539**/.510 | +.120/+.138 |
| | Residual Bottleneck MLP (10k) | 0.3077 | 0.3230 | **0.533** | 0.534 | 0.582 | 0.522 | +0.137 (0.21) |

### References


Mariet Allen, Minerva M. Carrasquillo, Cory Funk, Benjamin D. Heavner, Fanggeng Zou, Curtis S. Younkin, Jeremy D. Burgess, High-Seng Chai, Julia Crook, James A. Eddy, Nilüfer Ertekin-Taner, et al. Human whole genome genotype and transcriptome data for Alzheimer’s and other neurodegenerative diseases. *Scientific Data*, 3:160089, 2016. doi: 10.1038/sdata.2016.89.

Yoav Benjamini and Yosef Hochberg. Controlling the false discovery rate: A practical and powerful approach to multiple testing. *Journal of the Royal Statistical Society: Series B (Statistical Methodology)*, 57(1):289–300, 1995. doi: 10.1111/j.2517-6161.1995.tb02031.x.

Steven M. Corsello, Joshua A. Bittker, Zihan Liu, Joshua Gould, Patrick McCarren, Jodi E. Hirschman, Stephen E. Johnston, Anita Vrcic, Bang Wong, Mariya Khan, Todd R. Golub, et al. The Drug Repurposing Hub: a next-generation drug library and information resource. *Nature Medicine*, 23:405–408, 2017. doi: 10.1038/nm.4306.

Jason P. Fine and Robert J. Gray. A proportional hazards model for the subdistribution of a competing risk. *Journal of the American Statistical Association*, 94(446):496–509, 1999. doi: 10.1080/01621459.1999.10474144.

John F. Fullard, N. M. Prashant, Donghoon Lee, Deepika Mathur, Karen Therrien, Aram Hong, Clara Casey, Zhiping Shao, Marcela Alvia, Stathis Argyriou, Jaroslav Bendl, Panos Roussos, et al. Population-scale cross-disorder atlas of the human prefrontal cortex at single-cell resolution. *Scientific Data*, 12:951, 2025. doi: 10.1038/s41597-025-04687-5.

Mariano I. Gabitto, Kyle J. Travaglini, Victoria M. Rachleff, Eitan S. Kaplan, Brian Long, Jeanelle Ariza, Yi Ding, Joseph T. Mahoney, Nick Dee, Jeff Goldy, Ed S. Lein, et al. Integrated multimodal cell atlas of Alzheimer’s disease. *Nature Neuroscience*, 27:2366–2383, 2024. doi: 10.1038/s41593-024-01774-5.

Daniel E. Ho, Kosuke Imai, Gary King, and Elizabeth A. Stuart. MatchIt: Nonparametric preprocessing for parametric causal inference. *Journal of Statistical Software*, 42(8):1–28, 2011. doi: 10.18637/jss.v042.i08.

Shun-Fat Lau, Han Cao, Amy K. Y. Fu, and Nancy Y. Ip. Single-nucleus transcriptome analysis reveals dysregulation of angiogenic endothelial cells and neuroprotective glia in Alzheimer’s disease. *Proceedings of the National Academy of Sciences*, 117(41):25800–25809, 2020. doi: 10.1073/pnas.2008762117.

Hansruedi Mathys, Jose Davila-Velderrain, Zhuyu Peng, Fan Gao, Shahin Mohammadi, Jennie Z. Young, Madhvi Menon, Liang He, Fatema Abdurrob, Xueqiao Jiang, Anthony J. Martorell, Richard M. Ransohoff, Brian P. Hafler, David A. Bennett, Manolis Kellis, and Li-Huei Tsai. Single-cell transcriptomic analysis of Alzheimer’s disease. *Nature*, 570:332–337, 2019. doi: 10.1038/s41586-019-1195-2.

Hansruedi Mathys, Zhuyu Peng, Carles A. Boix, Matheus B. Victor, Noelle Leary, Sudhagar Babu, Ghada Abdelhady, Xinyi Xue, Kristine Ng, Karishma Ghafari, Jose Davila-Velderrain, Xueqiao Jiang, Randa Abdelaal, Kyriaki Galani, Julio Mantero, Shweta Bandyadka, Brandon T. Shepard, Zhaohui Qu, David A. Bennett, Manolis Kellis, and Li-Huei Tsai. Single-cell atlas reveals correlates of high cognitive function, dementia, and resilience to Alzheimer’s disease pathology. *Cell*, 186(20):4365–4385.e27, 2023. doi: 10.1016/j.cell.2023.08.039.

Avi J. Samelson, Nabeela Ariqat, Justin McKetney, G. Rohanitazangi, C. P. Bravo, R. Bose, Martin Kampmann, et al. CRISPR screens in iPSC-derived neurons reveal principles of tau proteostasis. *Cell*, 189(5):1517–1534.e19, 2026. doi: 10.1016/j.cell.2025.12.038.

Aravind Subramanian, Rajiv Narayan, Steven M. Corsello, David D. Peck, Ted E. Natoli, Xiaodong Lu, Joshua Gould, John F. Davis, Andrew A. Tubelli, Jacob K. Asiedu, Todd R. Golub, et al. A next generation Connectivity Map: L1000 platform and the first 1,000,000 profiles. *Cell*, 171(6):1437–1452.e17, 2017. doi: 10.1016/j.cell.2017.10.049.

Yingyue Zhou, Wei M. Song, Prabhakar S. Andhey, Amanda Swain, Tyler Levy, Kent R. Miller, Pietro L. Poliani, Matteo Cominelli, Sonia Grover, Susan Gilfillan, Marina Cella, Tyler K. Ulland, Konstantin Zaitsev, Akinori Miyashita, Takeshi Ikeuchi, Makoto Sainouchi, Akiyoshi Kakita, David A. Bennett, Julie A. Schneider, Matthew R. Nichols, Sean A. Beausoleil, Jason D. Ulrich, David M. Holtzman, Maxim N. Artyomov, and Marco Colonna. Human and mouse single-nucleus transcriptomics reveal TREM2-dependent and TREM2-independent cellular responses in Alzheimer’s disease. *Nature Medicine*, 26:131–142, 2020. doi: 10.1038/s41591-019-0695-9.
